# A hidden gustatory receptor shapes plant feeding in a zoophytophagous insect

**DOI:** 10.64898/2026.12.27.776718

**Authors:** Takuya Uehara, Kaoru Saeki, Aki Sagisaka, Tomoya Katsuno, Tomokazu Seko, Ritsuko Murakami, Masami Shimoda

## Abstract

Phytophagy has played a central role in insect diversification, yet the sensory mechanisms that allow insects to recognize and exploit plant resources remain poorly understood. Here, we investigated the molecular basis of plant feeding in the zoophytophagous mirid bug *Nesidiocoris tenuis*. Comparative transcriptomic analyses of phytophagous and zoophytophagous mirids identified a set of gustatory receptor candidates associated with phytophagy. Functional screening by RNA interference revealed that knockdown of a single receptor gene, *Ntgr1*, reduced plant-feeding activity and tomato damage, with no statistically significant effect on predatory feeding, indicating that plant and animal feeding are mediated, at least in part, by distinct molecular mechanisms. Unexpectedly, characterization of *Ntgr1* revealed a previously undetected 5’ coding region that was absent from transcriptome assemblies and genome annotations. This hidden coding sequence restores the canonical seven-transmembrane architecture of insect gustatory receptors and partially overlaps the coding region of a neighboring U3 small nucleolar ribonucleoprotein gene. Comparative genomic analyses further indicated that this unusual genomic organization is conserved among multiple mirid species. Together, these findings identify a gustatory receptor involved in plant feeding, provide insight into the sensory basis of phytophagy, and suggest that biologically important coding sequences can remain hidden within complex genomic architectures, highlighting the value of function-guided genome annotation.

## INTRODUCTION

Phytophagy is considered one of the key evolutionary innovations underlying the extraordinary diversification and ecological success of insects (Blaimer et al., 2023; Mitter et al., 1988; Stireman et al., 2021; Wiens et al., 2015). By gaining direct access to the vast biomass of terrestrial plants, insects expanded into a wide range of ecological niches. Insects are thought to have originated plant-feeding habits approximately 400 million years ago (Labandeira & Wappler, 2023; Xiao et al., 2025), and the subsequent radiation of angiosperms approximately 130 million years ago further promoted coevolution between insects and plants (Crane et al., 1995; Ehrlich & Raven, 1964; Peris & Condamine, 2024). To exploit plant resources, phytophagous insects must both recognize and select suitable host plants and overcome plant chemical defenses. While considerable progress has been made in understanding the latter, particularly through studies of detoxification enzymes and metabolic adaptations (Feyereisen, 2012; Simon et al., 2015), the molecular mechanisms by which insects recognize and select plants as feeding resources remain poorly understood (Shih et al., 2023; Zhang et al., 2019).

Chemosensation is essential for host-plant recognition and selection. In insects, chemosensory perception is mediated by several receptor families, including gustatory receptors (Grs), olfactory receptors (Ors), ionotropic receptors (Irs), pickpocket receptors (ppks) of the degenerin/epithelial sodium channel (DEG/ENaC) family (Fleischer et al., 2018; Joseph & Carlson, 2015). These receptors detect a broad range of chemical compounds and are thought to have diversified rapidly, resulting in very low sequence similarity among species (Gomes et al., 2025; Mitchell et al., 2026; Suzuki et al., 2018). Consequently, identifying new chemosensory receptor genes in insects by conventional homology-based approaches alone remains challenging. Yet identifying the chemosensory receptors that contributed to the evolution of phytophagy is essential for understanding how insects recognize and exploit host plants.

In this study, we used mirid bugs (Hemiptera: Miridae) to investigate how insects detect plant-derived cues and select plants as feeding resources. The Miridae provide an exceptional system for studying the evolution of phytophagy, as closely related species show feeding habits ranging from predation (zoophagy) to zoophytophagy and strict phytophagy (Jung & Lee, 2012). While many mirid species are phytophagous agricultural pests, *Nesidiocoris tenuis* is zoophytophagous and feeds on both arthropod prey and plant tissues (Pérez-Hedo et al., 2021). This species is widely used as a biological control agent, as it suppresses important agricultural pests while also obtaining nutrients from host plants (Cascone et al., 2024; Hinomoto et al., 2015; Totin et al., 2023; Urbaneja et al., 2012). Under certain conditions, however, *N. tenuis* can also damage tomato plants (Arnó et al., 2010; Calvo et al., 2009; Ingels et al., 2022; Nakano et al., 2019). Although the ecological consequences of phytophagy have been extensively documented, knowledge of the molecular mechanisms by which zoophytophagous mirids recognize and exploit plants as feeding resources remains very limited (Chinchilla-Ramírez et al., 2021; Pérez-Hedo et al., 2021). We therefore focused on the chemosensory mechanisms that may underlie these feeding behaviors.

To identify candidate genes associated with phytophagy, we first surveyed chemosensory receptor families by comparative transcriptomic analysis and then tested the candidates by RNA interference (RNAi) combined with feeding assays. We further reconstructed full-length gustatory receptor sequences from transcriptomic and genomic resources and investigated the evolutionary conservation of these genes across hemipteran species with diverse feeding habits. Through these analyses, we identified a gustatory receptor that contributes to plant-feeding behavior, uncovered a previously undetected 5′ coding region of this gene that overlaps a neighboring gene, and provided evidence that this receptor is evolutionarily conserved among mirid species.

## RESULTS

### Comparative transcriptomics identifies gustatory receptor candidates shared between zoophytophagous and phytophagous mirids

We hypothesized that chemosensory receptor genes shared between zoophytophagous and phytophagous species play important roles in phytophagy. To test this hypothesis, we assembled reference transcriptomes *de novo* for one zoophytophagous and three phytophagous species (Figure 1A). In total, 76,691, 60,198, 50,474, and 62,468 putative protein sequences were predicted from open reading frames (ORFs) in *N. tenuis*, *Stenotus rubrovittatus*, *Trigonotylus caelestialium*, and *Adelphocoris suturalis*, respectively, and all were retained for orthology inference.

**Figure 1.**
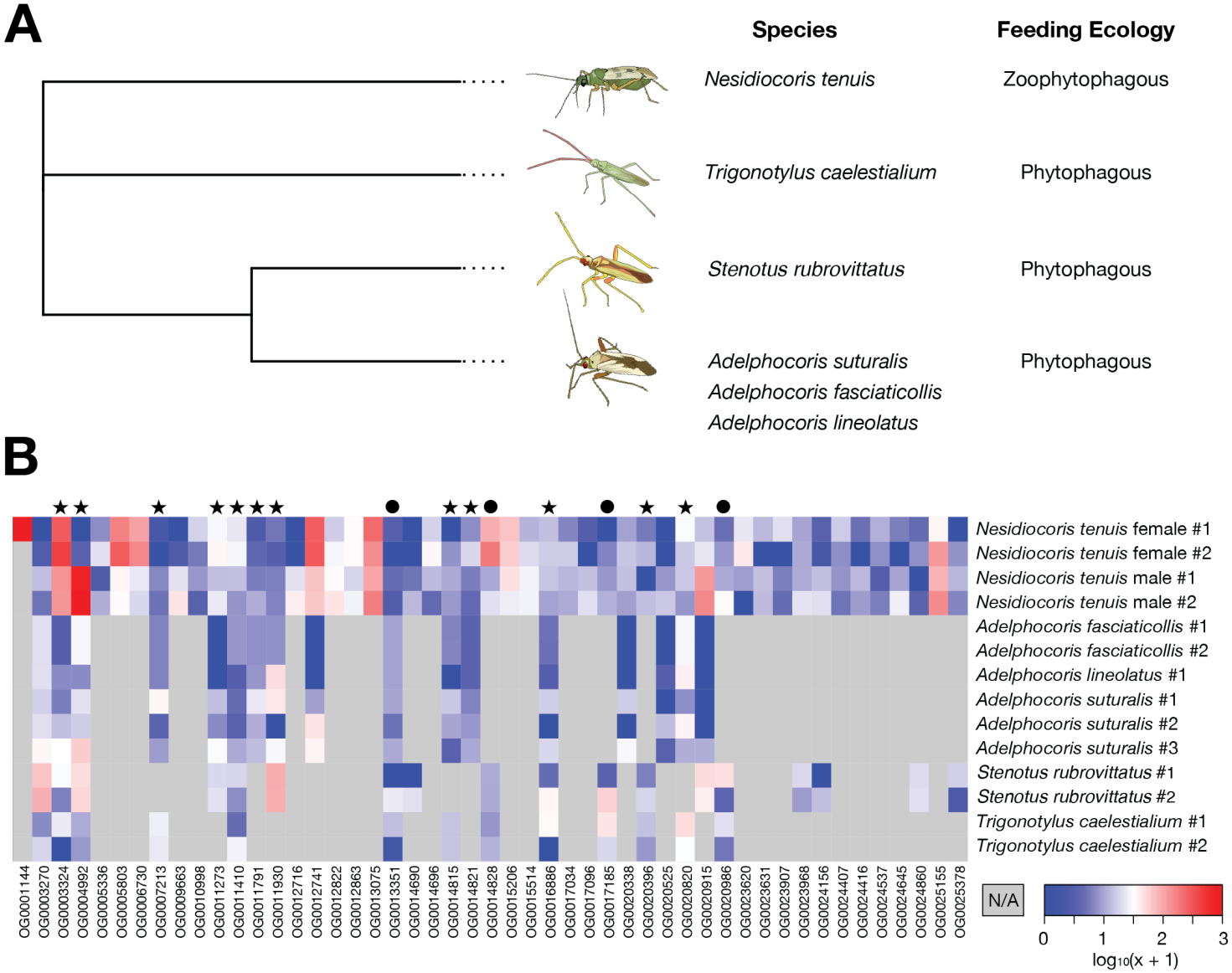
Phylogenetic relationships and expression patterns of gustatory receptor orthogroups across species with different feeding habits. **(A)** Phylogenetic relationships among the species examined, classified by feeding habit. The tree was inferred from single-copy orthologous genes identified by OrthoFinder. (B) Heatmap of transcript abundance (transcripts per million, TPM) for gustatory receptor (Gr) orthogroups (OGs) across species. Only genes with detectable expression in *N. tenuis* are included. Each row represents a species, and each column represents an OG. Transcript abundance is expressed as log_10_(TPM + 1). Transcript abundance is expressed as log_10_(TPM + 1). Male and female samples were analyzed separately for *N. tenuis*, whereas sexes were pooled for *S. rubrovittatus* and *T. caelestialium* due to limited sample availability. Available RNA-seq datasets from *Adelphocoris* species were also included in the analysis. As the expression data were obtained from different species without cross-species normalization, the heatmap illustrates expression patterns within each species rather than providing direct quantitative comparisons between species. Candidate genes for RNAi screening were represented by the longest contig assigned to each OG (Table 1). Stars and circles indicate Gr and non-Gr candidates, respectively.

**Table 1.** Correspondence between orthogroups and genes selected for RNAi screening, related to Figures 1 and 2.

| Orthogroup | Gene ID | BLAST top hit |
|---|---|---|
| OG0003270 | 15994 | Gustatory receptor 1 [*Cyrtorhinus lividipennis*] |
| OG0003324 | 2178 | GR32a |
| OG0004992 | 6075 | Gustatory and odorant receptor 22-like [*Halyomorpha halys*] |
| OG0007213 | 81322 | No hit |
| OG0011273 | 25 | Gustatory receptor 81i [*Halyomorpha halys*] |
| OG0011410 | 3628 | Gustatory and odorant receptor 63a |
| OG0011791 | 71395 | Gustatory receptor 28a [*Apolygus lucorum*] |
| OG0011930 | 8865 | Hypothetical protein [*Apolygus lucorum*] |
| OG0013351 | 53482 | OR family |
| OG0014690 | 12765 | Gustatory receptor 66b [*Apolygus lucorum*] |
| OG0014815 | 16532 | Gustatory and odorant receptor 24 [*Papilio xuthus*] |
| OG0014821 | 16621 | Gustatory receptor 1, partial [*Pyrrhalta maculicollis*] |
| OG0014828 | 17200 | OR family |
| OG0016886 | 11358 | Gustatory and pheromone receptor 32a [*Cimex lectularius*] |
| OG0017185 | 19494 | OR family |
| OG0020396 | 31188 | No hit |
| OG0020820 | 64457 | ORCO |
| OG0020986 | 81310 | OR family |

BLAST searches were performed on January 6, 2021.
An Orco ortholog was additionally included in the screening panel as a control representing the olfactory receptor pathway.

To identify orthologous genes, we performed reciprocal similarity searches among the reference transcriptomes and clustered orthologous genes into orthogroups (OGs), identifying 58,104 OGs across the four species. Transcript abundance was then estimated by mapping RNA-seq reads to the corresponding reference transcriptomes; reads from all *Adelphocoris* species were mapped to the *A. suturalis* reference transcriptome.

From the resulting OGs, members of the major insect chemosensory receptor families, namely Ors, Grs, Irs, and ppks were extracted on the basis of Pfam domains. Across the six species representing four genera, 56 Or, 63 Gr, 45 Ir, and 28 ppk OGs were identified (Figures 1B and S1). Among the chemosensory receptor families examined, Grs showed the highest proportion of *N. tenuis*-specific OGs (35.5%, 22/62 Grs), compared with Ors (16.1%, 9/56 Ors), Irs (13.3%, 6/45 Irs), and ppks (21.4%, 6/28 ppks) (Figures 1B and S1). We therefore focused subsequent analyses on the Gr family.

Applying the criterion that candidate genes be consistently expressed across biological replicates in the zoophytophagous species and in at least two phytophagous genera, we identified 17 candidate genes. After homology searches to remove genes annotated as non-Gr proteins, 13 Gr candidates associated with phytophagy remained (Figure 1B).

### RNAi screening implicates a gustatory receptor in plant feeding but not in predation

To determine whether any of the 13 candidate genes (Table 1) is involved in the feeding behavior of *N. tenuis*, we performed RNAi-based feeding assays. Double-stranded RNA (dsRNA) targeting each candidate gene was synthesized and delivered orally (Figure 2A). Quantitative real-time PCR of two selected genes confirmed that transcript abundance was reduced to approximately 10%–50% of control levels after dsRNA treatment (Figure S2A).

**Figure 2.**
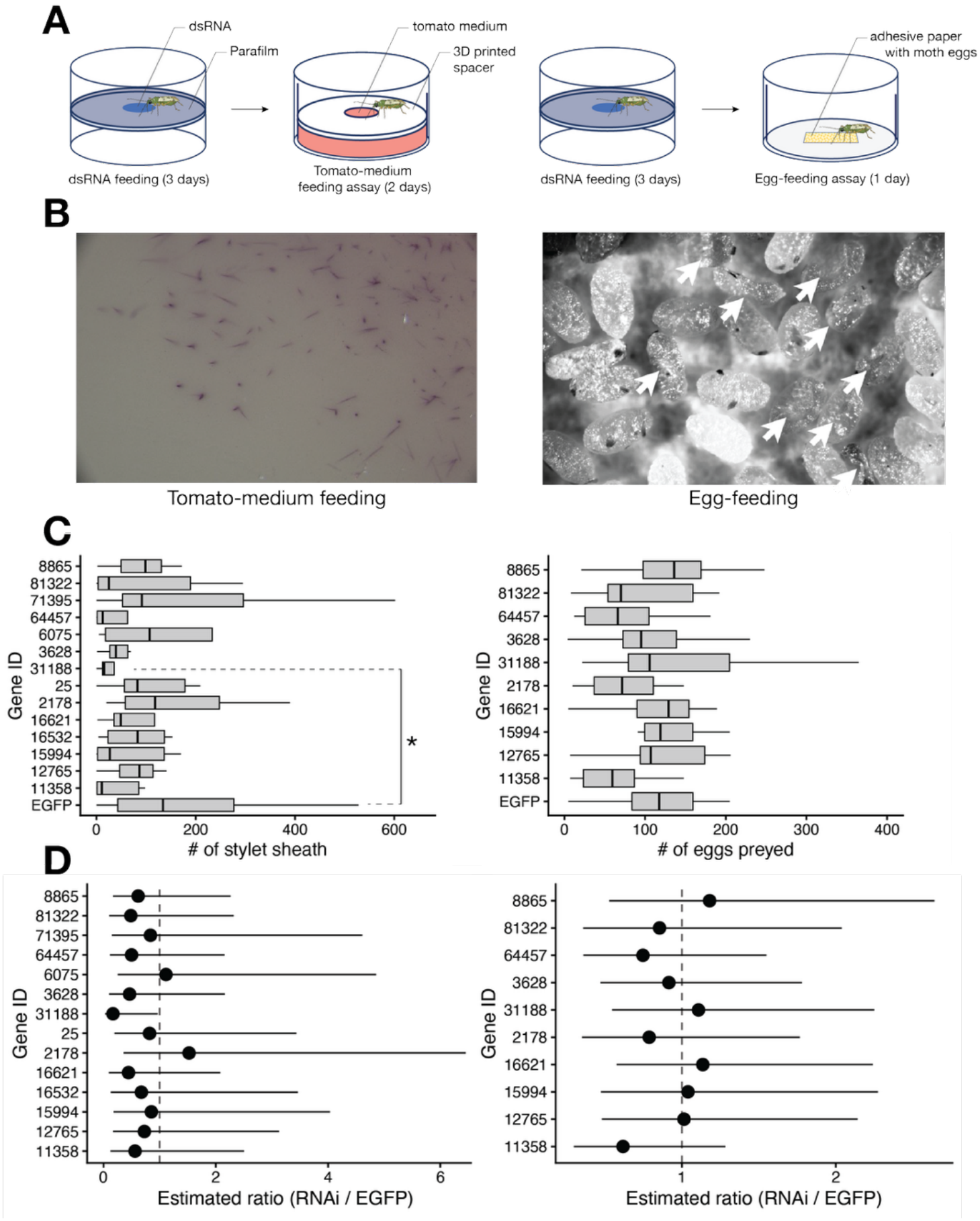
RNAi screening identifies a gustatory receptor candidate involved in plant feeding. (A) Schematic of the feeding assays used to evaluate the effects of RNAi on herbivorous (left) and carnivorous (right) feeding. (B) Representative images of stylet piercing sites (left) and preyed-on eggs (right). (C) RNAi screening of candidate genes potentially involved in herbivorous (left) and carnivorous (right) feeding. Feeding activity was compared between insects treated with dsRNA targeting candidate genes and those treated with control EGFP dsRNA. Boxes indicate the interquartile range (IQR), center lines indicate medians, whiskers extend to 1.5 × IQR, and points represent individual observations. \**p* < 0.05 (Dunnett-adjusted). (D) Ratios of estimated marginal means for target-gene knockdown (KD) relative to EGFP KD in herbivorous (left) and carnivorous (right) feeding assays. Points indicate estimated ratios, and error bars indicate 95% confidence intervals. Sample sizes were n = 8-14 insects for each RNAi treatment and n = 37 for the control dsRNA treatment in the herbivory assay, and n = 8-20 insects for each RNAi treatment and n = 18 for the control dsRNA treatment in the carnivory assay.

We first evaluated plant-feeding behavior in knockdown insects. When *N. tenuis* individuals were maintained for 2 days on agarose containing tomato juice, characteristic stylet piercings appeared on the agarose surface, indicating probing and feeding activity (Figure 2B, left). The number of piercings varied with dsRNA treatment (Figure 2C, left), and insects treated with dsRNA against several candidate genes produced fewer stylet piercings than those treated with control dsRNA targeting enhanced green fluorescent protein (EGFP). In particular, knockdown of Gene ID 31188 significantly reduced stylet piercing production relative to the EGFP control (Figure 2D, left; estimated ratio = 0.169, 95% CI = 0.0295–0.964; Dunnett-adjusted *p* = 0.0422). The estimated ratios for the other candidate genes varied, with several point estimates below 1; however, their confidence intervals were generally wide and included 1, indicating substantial uncertainty in the estimated effects.

We next examined whether the candidate genes affecting plant-feeding behavior also influenced predatory feeding. The 10 genes whose knockdown produced fewer stylet piercings than the EGFP control were selected for further analysis. When *N. tenuis* individuals were maintained for 1 day on moth eggs, the eggs showed characteristic signs of consumption, indicating predation activity (Figure 2B, right). Knockdown of Gene IDs 64457, 2178, and 11358 slightly reduced egg consumption, whereas knockdown of Gene ID 31188 modestly increased it; however, none of these effects was statistically significant (Figures 2C and 2D, right). Overall, knockdown of most candidate genes did not reduce predatory feeding relative to the EGFP control, while Gene ID 31188 emerged as a promising candidate involved in plant feeding. We therefore designated Gene ID 31188 as *Ntgr1* (*Nesidiocoris tenuis* gustatory receptor 1) and focused subsequent analyses on this gene.

### Ntgr1 knockdown reduces damage to tomato plants

To investigate whether *Ntgr1* contributes to plant damage under conditions resembling commercial cultivation, we conducted feeding assays on tomato seedlings in a greenhouse (Figure 3A). Tissue-specific expression analysis revealed that *Ntgr1* was expressed not only in the proboscis but also in the antennae and other tissues (Figure S2C). To facilitate systemic gene knockdown, we switched from oral delivery of dsRNA to injection for subsequent experiments. Following dsRNA injection, transcript abundance was reduced to approximately 2%–50% of control levels (Figure S2B). During the preparation of dsRNA for these experiments, we re-examined the PCR products used as templates for in vitro transcription and found that the template originally used for *Ntgr1* RNAi screening contained two independently amplified PCR fragments of similar size. Sequence analysis identified the additional fragment as *Ntarr* (*N. tenuis arrestin)* (Figure S3). To distinguish the effects of the two genes, we synthesized gene-specific dsRNAs targeting *Ntgr1* and *Ntarr* separately and evaluated both in subsequent experiments.

**Figure 3.**
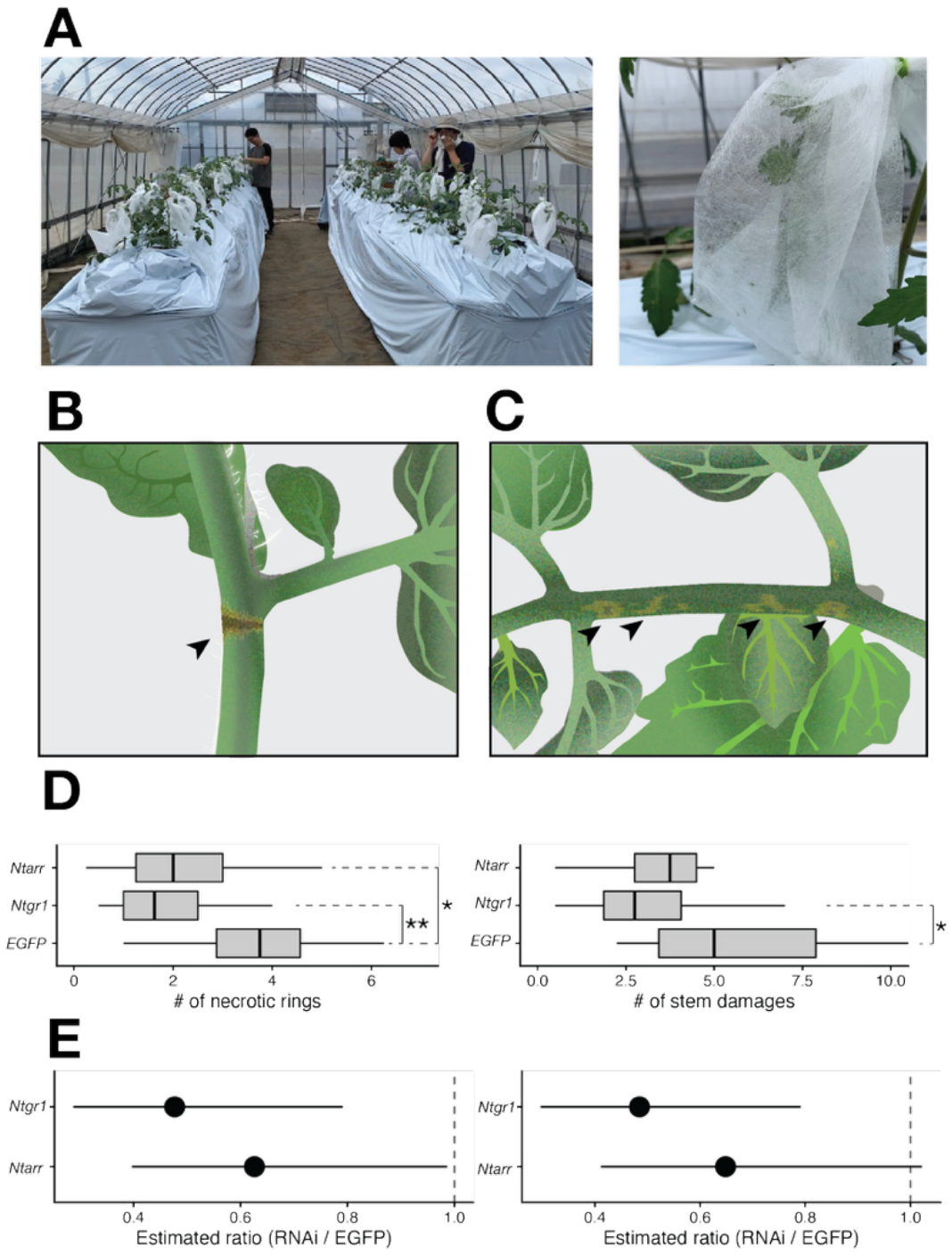
RNAi knockdown of a gustatory receptor candidate reduces plant damage in tomato. (A) Experimental setup for evaluating plant damage caused by insects after RNAi treatment (left). Ten insects (five males and five females) were released onto a compound leaf immediately below the apical bud of a tomato plant and confined within a plastic mesh bag for 5 days (right). All individuals shown are authors (AS, TK, TS) of this study. (B and C) Representative images of *N. tenuis*-induced damage to tomato plants: necrotic rings on stems (B) and stem lesions (C). Arrows indicate representative necrotic rings and stem lesions scored in the plant damage assay. (D) Plant damage quantified as necrotic rings (left) and stem lesions (right) after RNAi treatment. Boxes indicate the interquartile range (IQR), center lines indicate medians, whiskers extend to 1.5 × IQR, and points represent individual observations. \*\**p* < 0.01, \**p* < 0.05 (Dunnett-adjusted). (E) Ratios of estimated marginal means for target-gene knockdown (KD) relative to EGFP KD, based on necrotic rings (left) and stem lesions (right). Points indicate estimated ratios, and error bars indicate 95% confidence intervals. Damage was independently scored by four observers, and their scores were averaged for each replicate (n = 15).

We first quantified plant damage as the number of necrotic rings, a characteristic symptom of *N. tenuis* feeding (Figure 3B). The mean numbers of necrotic rings per stem in the EGFP, *Ntgr1*, and *Ntarr* RNAi treatments were 3.73 ± 1.47, 1.78 ± 1.05, and 2.34 ± 1.37, respectively (mean ± SE). Both *Ntgr1*- and *Ntarr*-knockdown insects produced significantly fewer necrotic rings than insects treated with EGFP dsRNA (Figures 3D and 3E, left; Dunnett-adjusted *p* = 0.002 and 0.042, respectively). We next quantified large lesions on the stem surface (Figure 3C). The mean numbers of lesions per stem in the EGFP, *Ntgr1*, and *Ntarr* treatments were 6.13 ± 3.64, 2.97 ± 1.78, and 3.97 ± 2.77, respectively, and *Ntgr1* knockdown insects produced significantly fewer lesions than the EGFP control (Figures 3D and 3E, right; Dunnett-adjusted *p* = 0.002).

Adult mortality appeared to be elevated in the *Ntarr* treatment, so we performed additional analyses accounting for differences in survival among treatments. After correction for survival, the reduction in plant damage in the *Ntarr* treatment was no longer statistically significant (Figure S4). In contrast, *Ntgr1* knockdown consistently reduced plant damage by both criteria, providing further evidence for the involvement of *Ntgr1* in plant feeding. (Figure S4).

### Full-length Ntgr1 contains a hidden 5′ coding region and groups with bitter receptors

Translation of the *Ntgr1* contig from the *de novo* transcriptome assembly yielded a sequence with only five predicted transmembrane domains (Figure S5B), suggesting that the assembled sequence was incomplete. A full-length *Ntgr1* sequence could not be recovered even from the genome assembly generated in our previous study (Shibata et al., 2024). Alignment of the partial Ntgr1 amino acid sequence with Grs from other hemipteran insects indicated that the recovered sequence corresponded primarily to the C-terminal region of the receptor (Figure S5A), suggesting that the 5′ region was missing. However, neither SMARTer 5’ rapid amplification of cDNA ends (RACE) nor long-read RNA sequencing recovered the 5’ region of *Ntgr1*, presumably due to its low expression level.

We next extended our search to the upstream genomic region. By screening for candidate translation initiation sites with Kozak consensus sequences whose predicted amino acid sequences showed the alternating hydrophobic and hydrophilic regions characteristic of insect Grs, we identified a plausible start codon approximately 1,000 bp upstream of the previously obtained cDNA sequence. This candidate coding region overlapped the 3′ end of the upstream U3 small nucleolar ribonucleoprotein (RNP) gene by 29 bp (Figure 4A). RT-PCR with a forward primer designed in the predicted start codon region amplified a transcript continuous with the originally identified *Ntgr1* cDNA, supporting the proposed transcript structure and yielding a putative full-length *Ntgr1* sequence (Figure 4B).

**Figure 4.**
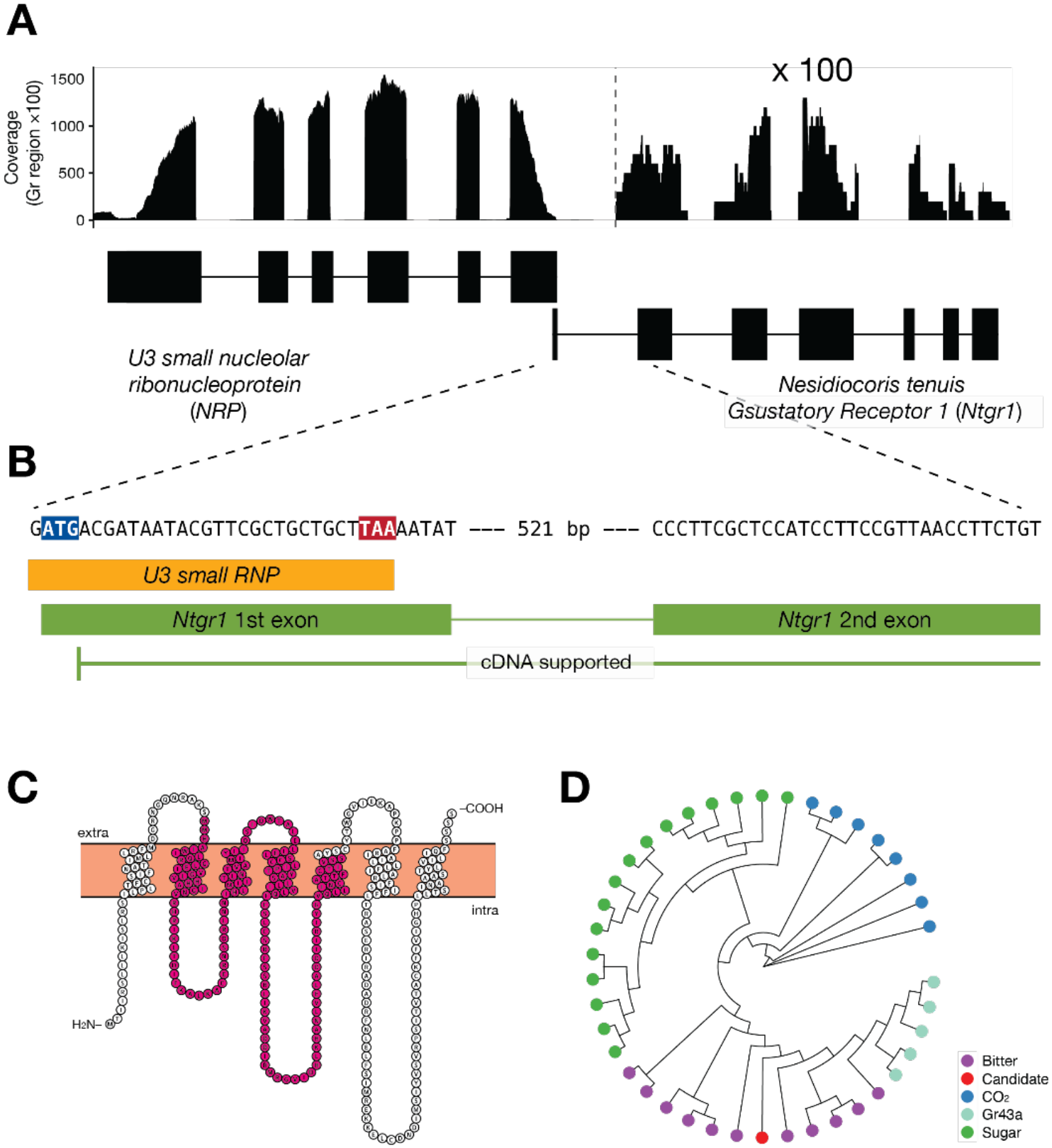
Experimental validation reveals a hidden 5′ region of a gustatory receptor gene overlapping an adjacent coding sequence. (A) Gene model and sequencing coverage across the gustatory receptor (Gr) locus and the adjacent U3 small nucleolar ribonucleoprotein (RNP) gene. The Gr gene model includes the experimentally supported 5′ exon, which overlaps the RNP coding region. Read coverage across the locus illustrates the transcriptional evidence supporting the gene models; exons, introns, and transcriptional orientations are shown schematically. (B) Experimental validation of the Gr 5′ region and its genomic overlap with RNP. The 5′ region was amplified by RT-PCR and confirmed by Sanger sequencing, supporting the predicted Gr exon and its splice junction. The genomic arrangement shows the overlap between the Gr 5′ exon and the RNP coding region, with the relevant exon–intron boundaries and translation start site indicated. Blue and red highlights indicate the start codon of *Ntgr1* and the stop codon of the RNP gene, respectively. (C) Predicted transmembrane topology of the Gr protein, visualized with Protter and validated with DeepTMHMM. The protein contains seven predicted transmembrane helices, consistent with the characteristic topology of insect Grs. Red-highlighted residues indicate the RNAi target site. (D) Phylogenetic tree of insect Grs showing representative receptors with experimentally characterized ligands.

To assess the integrity of the reconstructed sequence, we reanalyzed its translated amino acid sequence with transmembrane domain prediction tools. Unlike the partial sequence, the reconstructed Ntgr1 protein was predicted to contain seven transmembrane domains, consistent with the characteristic architecture of insect Grs (Figures 4C and S5B). Structural prediction with ColabFold also generated a seven-transmembrane receptor-like structure, further supporting the reconstructed full-length sequence.

To explore the potential function of Ntgr1, we reconstructed a phylogenetic tree of Ntgr1 and 40 insect Grs with experimentally characterized functions, in which Ntgr1 clustered within a clade of bitter receptors (Figure 4D). A second analysis of 169 Gr sequences, many of them functionally uncharacterized, produced a similar result (Figure S6), supporting the placement of Ntgr1 within the bitter receptor lineage.

### The RNP–Gr syntenic arrangement is conserved in multiple mirid species

To determine whether the hidden 5’ coding region of *Ntgr1* is unique to *N. tenuis* or conserved in related species, we searched publicly available high-quality hemipteran genome assemblies by TBLASTN, using the U3 small RNP gene and *Ntgr1* as queries.

The U3 small RNP gene was identified in all species examined, whereas a tandem syntenic arrangement of the U3 small RNP gene and an *Ntgr1* homolog was detected in eight species, all belonging to the family Miridae (Figure 5). This result suggests that the unusual genomic organization associated with *Ntgr1* is conserved in multiple mirid species. We also examined the published genome assembly of a European strain of *N. tenuis* (Ferguson et al., 2021); however, the scaffold containing the U3 small RNP gene terminated immediately downstream of the gene, precluding assessment of the presence or absence of an *Ntgr1* homolog and the associated syntenic structure.

**Figure 5.**
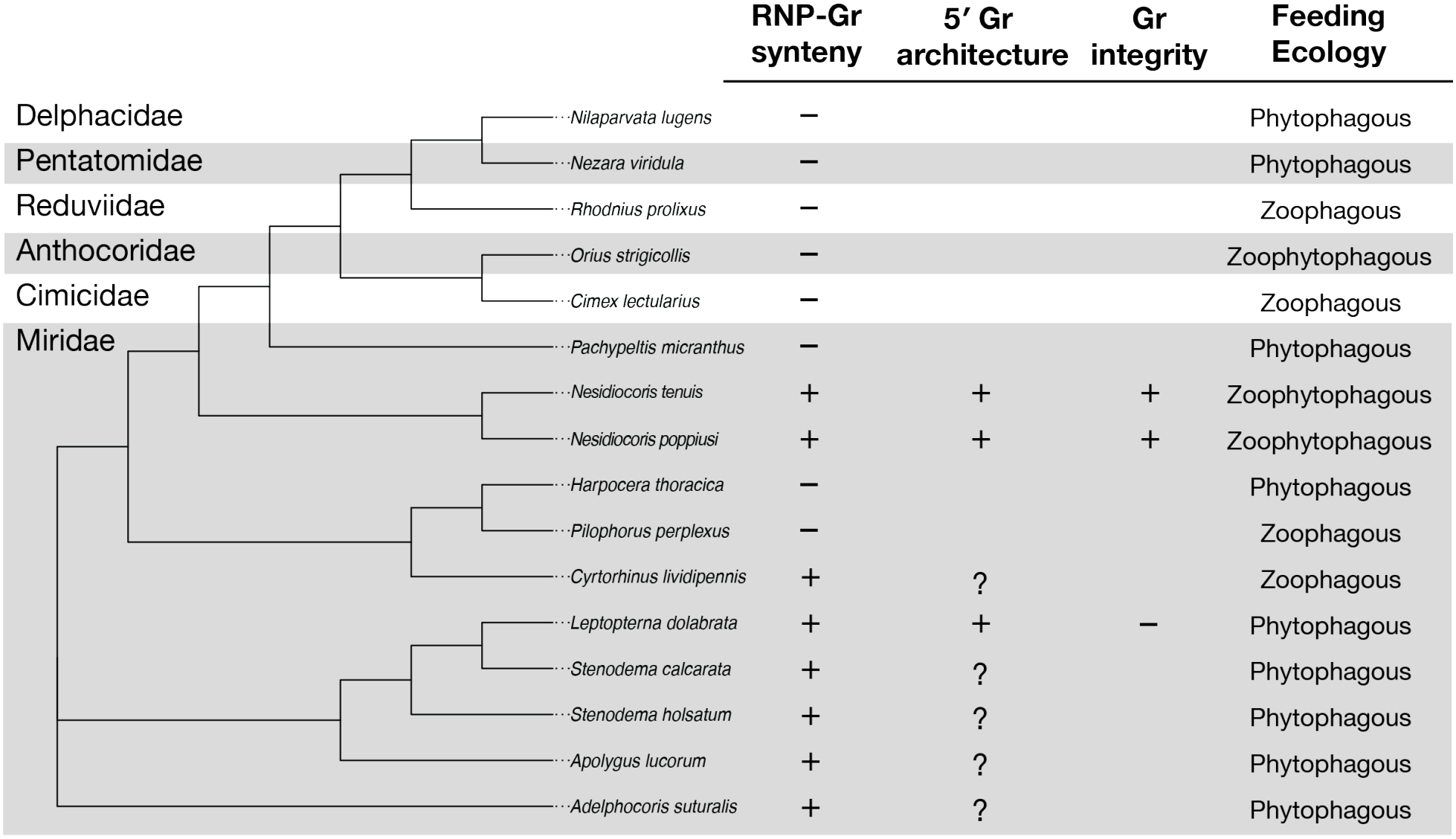
Comparative genomics reveals conserved RNP–Gr synteny and variation in gustatory receptor gene architecture. Phylogenetic relationships among 16 hemipteran species, inferred from 645 single-copy BUSCO proteins, shown together with annotations of RNP–Gr genomic organization, Gr gene architecture, Gr integrity, and feeding ecology. Gr architecture and integrity were classified on the basis of available genomic and gene-model evidence. Unresolved loci do not necessarily indicate absence of the gene or genomic arrangement.

To further examine conservation of the gene structure, we aligned the Ntgr1 protein sequence against each genome assembly. Putative *Ntgr1* orthologs were recovered from two *Nesidiocoris* species and from *Leptopterna dolabrata* (Figure S7A); in the remaining species, the available data were insufficient to determine whether the gene structure was conserved. On inspection of coding-sequence integrity, the orthologs from the two *Nesidiocoris* species encoded apparently intact proteins and retained the characteristic gene structure observed in *N. tenuis*, whereas the predicted *L. dolabrata* sequence contained multiple premature stop codons, precluding confirmation of functional conservation in this species (Figure S7B).

## DISCUSSION

### A gustatory receptor contributes specifically to plant feeding

In this study, we identified candidate phytophagy-associated genes by comparative transcriptomic analysis and evaluated them by RNAi. Knockdown of several candidate Gr genes tended to reduce plant-feeding activity, with *Ntgr1* knockdown producing the strongest and only statistically significant effect. Silencing *Ntgr1* reduced feeding activity in agarose-based behavioral assays and decreased damage to tomato plants under greenhouse conditions, with no clear effect on predatory feeding. These results suggest that *Ntgr1* plays an important role in plant feeding, although its contribution to predatory feeding remains unclear. They further raise the possibility that plant and predatory feeding involve partially distinct chemosensory pathways.

Zoophytophagous insects provide a unique opportunity to compare the recognition, selection, and consumption of animal prey and plant tissues within a single species. As both dietary preferences can be examined within the same genome and nervous system, these insects offer a natural system for investigating the evolution of feeding specialization.

The molecular mechanisms underlying phytophagy remain less well understood than those involved in overcoming plant chemical defenses (Heidel-Fischer & Vogel, 2015; Peláez et al., 2023). Recent studies have begun to elucidate the molecular genetic basis of herbivory and host-plant interactions (Nallu et al., 2018). Our results show that suppressing a single gustatory receptor gene can alter plant-feeding behavior and reduce plant damage, providing functional evidence that chemosensory perception contributes directly to phytophagy in zoophytophagous insects.

### Potential role of Ntgr1 in plant-feeding adaptation

Insect Grs detect an extraordinarily diverse range of compounds, including water-soluble substances such as sugars and bitter compounds and gaseous molecules such as CO_2_ (Gomes et al., 2025; Gomes et al., 2024; Jones et al., 2007). Our phylogenetic analysis placed *Ntgr1* within a clade of receptors associated with bitter-compound detection, raising the possibility that Ntgr1 detects plant secondary metabolites that are aversive or toxic to many insects but have been co-opted as host-recognition and feeding cues in *N. tenuis*. Similar adaptations have been reported in specialist herbivores, including the recognition of glucosinolates such as sinigrin by *Pieris* butterflies and the use of Rutaceae-specific secondary metabolites for host selection and feeding by *Papilio* butterflies (Murata et al., 2011; Ohsugi et al., 1991; Traynier & Truscott, 1991; Yang et al., 2021). In this context, Ntgr1 may have originated from an ancestral bitter receptor but acquired a new role in promoting plant feeding.

In our laboratory feeding assays, *Ntgr1* knockdown reduced probing activity on agarose media containing plant-derived components, suggesting that Ntgr1 promotes the recognition of plant-derived chemical cues and stimulates probing behavior. Expression of *Ntgr1* in the proboscis, tarsi, and antennae (Figure S2B) suggests that it may function at multiple stages of host assessment and feeding. However, the present study shows only that *Ntgr1* contributes to plant-feeding behavior; the ligands recognized by this receptor and the neural responses elicited by its activation remain unknown, and tissue-level expression data alone cannot identify the sensory neurons expressing *Ntgr1* or define its precise physiological role. Further studies, including ligand identification and functional characterization of receptor-expressing neurons, will be required to clarify how Ntgr1 regulates plant-feeding behavior.

### Implications of the hidden, overlapping Ntgr1 gene structure

We identified a previously unrecognized 5’ coding region of *Ntgr1* that was not captured by conventional gene models and that overlaps the coding sequence of the adjacent U3 small RNP gene. This finding highlights at least two important issues.

First, it illustrates the limitations of current gene annotation approaches. Insect Grs are often expressed at low levels and show extensive sequence divergence (Gomes et al., 2025; Xu, 2020), which can hinder accurate reconstruction of full-length gene models. Here, neither standard gene prediction methods nor transcriptome-based approaches resolved the complete structure of *Ntgr1*, and even targeted experimental approaches, including 5′ RACE and long-read RNA sequencing, failed to recover the missing region. These observations suggest that annotation may be incomplete when genes with low expression are embedded within structurally complex genomic regions, particularly those overlapping neighboring genes. Importantly, the complete structure of *Ntgr1* would likely have remained undetected without the combination of functional screening, re-examination of gene structure, and experimental validation.

Second, the overlapping gene structure itself may have important evolutionary and regulatory implications. Such arrangements require particular care in defining gene boundaries, as mutations within the overlapping region could affect both coding sequences simultaneously (Chen et al., 2019). Overlapping protein-coding genes have been reported across a wide range of taxa and are increasingly recognized as important components of genome evolution (Wright et al., 2022). Some overlapping gene pairs show coordinated expression, suggesting potential regulatory interactions between neighboring genes. Although the arrangement observed here raises the possibility that expression of the upstream U3 small RNP gene influences *Ntgr1* expression, the broad expression of the U3 small RNP gene and the tissue-specific expression of *Ntgr1* suggest that any such interaction is likely to be limited.

### Evolutionary conservation of the hidden Ntgr1 locus

Across the taxa examined, the neighboring U3 small RNP gene was broadly conserved, and the syntenic arrangement involving the hidden Gr locus was identified in eight mirid species. Furthermore, an apparently intact *Ntgr1* homolog was recovered from an additional zoophytophagous species. These observations suggest that the overlapping gene structure identified for *Ntgr1* is not restricted to *N. tenuis*.

Nevertheless, the available evidence is insufficient to determine how broadly this unusual genomic organization is conserved across the Miridae. As high-quality genome assemblies are available for only a few species, further evaluation will require additional genomic resources together with detailed analyses of local synteny and coding-region overlap.

Moreover, conservation of genomic organization does not necessarily imply conservation of gene function. In *L. dolabrata*, for example, a Gr-like sequence was identified within the conserved syntenic region, but its predicted coding sequence contained multiple premature stop codons; thus, although the genomic arrangement may be retained, the encoded receptor may no longer be functional. These observations highlight the importance of evaluating genomic conservation and coding-sequence integrity separately when reconstructing the evolutionary history of hidden Gr loci.

### Implications for biological control

Beyond its significance for understanding the molecular basis of phytophagy, the identification of *Ntgr1* may have practical implications for biological control. Zoophytophagous insects are valuable natural enemies, as they can persist in crop systems even when prey densities are low; however, their plant feeding can also damage crops (Pérez-Hedo et al., 2021; Puentes et al., 2018). Our results raise the possibility that plant feeding and predatory feeding are at least partially separable traits.

However, whether disrupting *Ntgr1* can reduce plant feeding while preserving predation remains unknown. Future studies should therefore evaluate not only plant feeding and crop damage but also predation, survival, development, and reproductive performance in genetically modified lines. Such analyses will be essential for clarifying the ecological and evolutionary significance of *Ntgr1* and its potential utility in biological control programs.

### Limitations of the study

Although RNAi-mediated knockdown of *Ntgr1* consistently reduced plant feeding and tomato damage, this study has several limitations. Most importantly, the relationship between *Ntgr1* expression and feeding phenotype was evaluated by RNAi alone; independent validation using gene knockout approaches would strengthen the evidence for a causal role of *Ntgr1* in plant feeding.

## RESOURCE AVAILABILITY

## Lead contact

Requests for further information and resources should be directed to and will be fulfilled by the lead contact, Takuya Uehara.

## Materials availability

Materials generated in this study are available from the lead contact upon request.

## Data and code availability

Sequence data generated in this study have been deposited in the DDBJ Sequence Read Archive (DRA) under BioProject accession number PRJDB42806.

All original code has been deposited at GitHub (https://github.com/tue132/Uehara_et_al_NtGR1_2026).

Any additional information required to reanalyze the data reported in this paper is available from the lead contact upon request.

## ACKNOWLEDGMENTS

We thank Laura B. Duvall and Olena Riabinina for their constructive comments on the manuscript. We also thank the members of the Insect Resource Utilization Group for their support throughout this study. This work was supported by JSPS KAKENHI (20H02992 to T.U. and M.S.) and in part by the Cabinet Office, Government of Japan, Cross-ministerial Moonshot Agriculture, Forestry and Fisheries Research and Development Program (JPJ009237 to T.U.).

## AUTHOR CONTRIBUTIONS

T.U. conceptualized and designed the experiments. T.U. performed RNA-seq analyses, de novo transcriptome assembly, ortholog identification, comparative genomic analyses, and Gr gene characterization. T.U. and K.S. performed behavioral experiments. A.S., R.M., T.K., and T.S. designed and performed the greenhouse evaluation of plant damage. M.S. contributed to data interpretation. T.U. prepared the figures and wrote the manuscript with feedback and edits from all authors.

## SUPPLEMENTAL INFORMATION

Document S1. Figures S1–S7 and Tables S1

## MATERIALS AND METHODS

### Insects

*Nesidiocoris tenuis* was obtained from Agrisect Inc. and maintained on *Ephestia kuehniella* Zeller eggs (Ga-Ran; Agrisect Inc., Ibaraki, Japan) as food and on *Plectranthus amboinicus* (Lamiaceae) as an oviposition substrate and moisture source. Bugs were reared at 25 ± 1 °C, 50%–70% relative humidity, and a 16:8 h light:dark photoperiod. *Stenotus rubrovittatus* and *Trigonotylus caelestialium* were collected from an experimental field of the Institute of Agrobiological Sciences, National Agriculture and Food Research Organization (NARO), Tsukuba, Ibaraki, Japan (36.05°N, 140.09°E).

### Total RNA extraction and de novo transcriptome analysis

Reference transcriptomes for comparative analyses were generated by de novo assembly. Total RNA of *N. tenuis*, *S. rubrovittatus*, and *T. caelestialium* was extracted using TRIzol RNA Isolation Reagent (Cat. No. 15596026, Thermo Fisher Scientific). Total RNA was extracted separately from the heads and whole bodies of male and female *N. tenuis*, while the sexes were pooled for *S. rubrovittatus* and *T. caelestialium* due to the limited number of individuals collected. For *Adelphocoris* species, we used public data from the Sequence Read Archive (SRA) (Af: SRR6292184, Al: SRR6322463, As: SRR6322944, As: SRR6322963, Af: SRR6322964, As: SRR6322965, (Xu et al., 2019)). RNA libraries were prepared using the TruSeq Stranded mRNA Library Preparation Kit (Illumina, San Diego, CA, USA) according to the manufacturer’s instructions and sequenced on an Illumina NovaSeq 6000 platform to generate 150-bp paired-end reads.

Sequencing reads were trimmed using Trimmomatic v0.39 (Bolger et al., 2014), and quality control was performed using fastp v0.19.10 (Chen et al., 2018). Transcriptomes were assembled *de novo* for each species using Trinity v2.8.3 (Grabherr et al., 2011) with default parameters.

### Identification of herbivory-related genes

To identify orthologous genes that are commonly highly expressed, raw RNA-seq reads were pseudoaligned to the Trinity reference transcriptomes using kallisto v0.46.2 (Bray et al., 2016), and expression counts were obtained. ORFs were predicted using TransDecoder v5.5.0 (Haas et al., 2013). All predicted protein sequences were retained for orthology inference. Orthologous genes were identified from the reference transcriptomes using OrthoFinder v2.5.1 (Emms & Kelly, 2019). Protein sequences were searched against the Pfam database using HMMER v3.2.1 (Eddy, 2011). Sequences containing the Pfam domains 7tm_7 (insect gustatory receptor), 7tm_6 (insect olfactory receptor), Lig_chan (ionotropic receptor-related ligand-gated ion channel), or ASC (ppk/DEG/ENaC family) were retained as candidate chemosensory receptors. When multiple redundant contigs from a given species were assigned to the same OG, the longest contig was selected as the representative sequence for that OG. The correspondence between OGs, selected contigs, and RNAi target gene IDs is provided in Table 1.

Expression patterns of each OG across species were visualized as heatmaps. On the working hypothesis that genes commonly expressed in both zoophytophagous and phytophagous species are likely to play important roles in phytophagy, candidate phytophagy-associated genes were defined as OGs consistently detected across biological replicates in the zoophytophagous species and expressed in at least two phytophagous species. In addition to the Gr candidates, one ortholog of the odorant receptor co-receptor (Orco) was included in the screening panel to represent the olfactory receptor pathway and assess the potential contribution of olfactory signaling to feeding behavior.

### Evaluation of herbivory and carnivory

To investigate the roles of the candidate genes in herbivorous and carnivorous feeding, feeding assays were conducted with RNAi-mediated knockdown individuals. The dsRNA for RNAi experiments was prepared by a PCR-based method following the protocol of the T7 RiboMAX Express RNAi System (P1700, Promega, Madison, WI, USA). Primers were designed to target regions of approximately 500 bp in the Trinity contig sequences (Table S1). Amplification was first confirmed using cDNA synthesized from total RNA extracted from the whole bodies of 10 individuals; when amplification was successful, the target regions were re-amplified with primers carrying T7 promoter sequences at their 5′ ends. The resulting PCR products were used as templates for in vitro transcription of single-stranded RNA, which was then annealed to generate dsRNA.

The dsRNA was diluted with nuclease-free water to 500 ng/µL. A Petri dish (33 mm in diameter) was covered with Parafilm (Amcor Flexibles North America, Inc., Chicago, IL, USA), and 2 µL of the diluted dsRNA solution was dispensed onto the center of the film. The solution was then covered with a second piece of Parafilm, which spread it into a thin layer between the two films. A second Petri dish was placed over the first as a lid, and insects were maintained in this enclosed space for 3 days to ingest the dsRNA solution orally. To facilitate uptake of the solution from the Parafilm surface, leaves of *P. amboinicus* were rubbed against the film. The gene-silencing effect of oral dsRNA administration was confirmed by quantifying the expression of representative genes by quantitative PCR (qPCR).

Feeding assays were conducted with the resulting knockdown (KD) individuals. In the herbivory assay, herbivorous feeding activity was evaluated as the number of stylet piercings in an agarose-based diet containing 10% tomato juice (Del Monte Salt-Free Tomato Juice, Kikkoman Beverage Co., Ltd., Tokyo, Japan), which was strained through filter paper before use to remove tomato pulp. The molten medium was poured into a Petri dish, and a 3D-printed support structure was floated on its surface, restricting the accessible feeding area to a circle 5 mm in diameter and preventing the insects from contacting the rest of the medium. Insects were maintained on the medium for 2 days, after which the number of stylet piercings was counted. As the piercings were not directly visible, the medium was stained with Delafield’s hematoxylin solution (Cat. No. 03971; Sigma-Aldrich, St. Louis, MO, USA) immediately before counting.

In the carnivory assay, predatory feeding activity was evaluated as the number of moth eggs consumed. Moth eggs were spread evenly over double-sided adhesive tape (5 × 10 mm, 0.09 mm thick; NW-10, Nichiban Co., Ltd., Tokyo, Japan) attached to a circular piece of filter paper, which was placed on the bottom of a Petri dish covered with a lid. Insects were maintained in the dish for 1 day, after which the eggs were examined under a microscope and the number of eggs that had been consumed and crushed was recorded (Chinchilla-Ramírez et al., 2020).

### Evaluation of plant damage after Gr knockdown

A dsRNA solution (500 ng/µL) was injected into the thorax or abdomen of third-instar nymphs using a microinjector (IM-401, Narishige Co., Ltd., Tokyo, Japan). To evaluate the effect of knockdown on damage to whole plants, KD individuals were released onto tomato plants grown in a greenhouse. Ten insects (five males and five females) were placed on a compound leaf immediately below the apical bud of each plant and confined in a plastic mesh bag. The insects were allowed to feed for 5 days, and feeding damage was assessed 15 days later.

Damage was evaluated by two criteria, necrotic rings and lesions, in 16 replicates per treatment. To minimize variation among observers, four observers independently assessed feeding damage in all 16 replicates, and the mean of their counts was used as the value for each replicate.

### Identification of full-length *Ntgr1*

To obtain the full-length *Ntgr1* sequence, the known 882 bp region was used as a query for BLAST searches against the assembled transcriptome. Amino acid sequences of homologous full-length receptors were aligned to identify potentially missing regions in the target transcript. SMARTer 5′ RACE and Nanopore cDNA sequencing were then performed to recover the missing 5′ region; however, these approaches did not yield a complete transcript sequence. Therefore, putative translation start sites were inferred by searching for Kozak consensus sequences within approximately 1,000 bp upstream of the known region. Candidate start positions were further evaluated on the basis of the presence of alternating hydrophobic and hydrophilic amino acid stretches characteristic of insect chemoreceptors. Plausible exon–intron structures were reconstructed according to canonical splice junction motifs (GT-AG), and hypothetical full-length transcript models were generated. The resulting amino acid sequences were evaluated using DeepTMHMM v1.0.57 (Hallgren et al., 2022) and ColabFold to assess the presence of transmembrane domains and overall structural plausibility. Finally, transcript structures were experimentally validated by RT-PCR using primers designed around the predicted translation initiation region.

### Identification and conservation analysis of *Ntgr1* orthologs in related species

To investigate the evolutionary conservation of *Ntgr1* and identify its orthologs in related species, TBLASTN searches (BLAST v2.17.0+) were performed with the Ntgr1 amino acid sequence as the query against publicly available high-quality genome assemblies of *Adelphocoris suturalis* (GCA_030762985.1_ASM3076298v1), *Apolygus lucorum* (GCA_009739505.2_ASM973950v2), *Cimex lectularius* (GCF_000648675.2_Clec_2.1), *Cyrtorhinus lividipennis* (GCA_019603395.1_ASM1960339v1), *Harpocera thoracica* (GCA_964273525.1_ihHarThor2.1), *Leptopterna dolabrata* (GCA_954871275.1_ihLepDola1.1), *Nesidiocoris poppiusi* (GCA_054131525.1_ASM5413152v1), *Nesidiocoris tenuis* (GCA_036186465.1_ASM3618646v1), *Nezara viridula* (GCA_928085145.1_PGI_NEZAVIv3), *Nilaparvata lugens* (GCF_014356525.2_ASM1435652v1), *Orius strigicollis* (GCA_046618645.1_ASM4661864v1), *Pachypeltis micranthus* (GCA_020466155.1_ASM2046615v1), *Pilophorus perplexus* (GCA_955831195.1_ihPilPerp1.1), *Rhodnius prolixus* (GCF_049639745.1_Rpr), *Stenodema calcarata* (GCA_963920205.1_ihSteCalc1.1) and *Stenodema holsatum* (GCA_977066485.1_ihSteHols2.1). For species with significant hits, an additional TBLASTN search was conducted using the amino acid sequence of the U3 small RNP gene located upstream of the Gr gene in *N. tenuis* to determine whether the tandem genomic arrangement was conserved. In species with conserved synteny, gene models of the putative *Ntgr1* orthologs were predicted using Miniprot v0.18-r281 (Li, 2023). The predicted coding sequences were then inspected for integrity, including the presence of intact ORFs and the absence of premature stop codons.

### Phylogenetic analysis

Phylogenetic relationships among four mirid species were inferred from single-copy orthologous genes identified by OrthoFinder v2.5.1; the 334 OGs containing exactly one gene from each species were retained.

Phylogenetic relationships among the 16 hemipteran species were inferred from single-copy orthologs identified with Benchmarking Universal Single-Copy Orthologs (BUSCO) v6.1.0 and the insecta_odb10 dataset; the 645 BUSCO genes present as complete single-copy genes in all 16 species were selected.

For both datasets, the protein sequences of each orthologous gene were aligned individually using MAFFT v7.526 (Katoh et al., 2002), and the resulting alignments were concatenated into supermatrices. Maximum-likelihood phylogenetic trees were inferred using IQ-TREE v3.1.3 (Wong et al., 2026), with partition-specific substitution models selected using ModelFinder Plus and partition merging (-m MFP+MERGE). Branch support was assessed using 1,000 ultrafast bootstrap replicates and 1,000 SH-aLRT replicates.

To investigate the phylogenetic placement of the candidate Grs, their amino acid sequences were analyzed together with reference Gr sequences from *Drosophila melanogaster*, *Anopheles gambiae*, *Aedes aegypti*, and *Bombyx mori* (accessions, functional annotations, and supporting evidence are provided in Table S2). Amino acid sequences were aligned using the L-INS-i algorithm implemented in MAFFT v7.526 (--localpair --maxiterate 1000). Maximum-likelihood gene trees were inferred using IQ-TREE v3.1.3, with substitution models selected using ModelFinder (-m MFP). Branch support was assessed using 1,000 ultrafast bootstrap replicates with bootstrap-tree optimization (-bnni) and 1,000 SH-aLRT replicates. Trees were interpreted as unrooted. To assess sensitivity to reference-sequence sampling, alignment and phylogenetic inference were repeated separately with reference panels of 169 and 40 sequences, the latter comprising functionally characterized receptors and explicitly annotated candidates.

### Statistical analysis

The numbers of stylet piercings and consumed eggs per individual were analyzed with a GLMM with a negative binomial error distribution and a log link function, including RNAi treatment as a fixed effect and experimental date as a random intercept to account for variation among experimental batches. Each RNAi treatment was compared with the EGFP control using Dunnett’s multiple-comparison procedure.

To quantify effect sizes, ratios of stylet piercing and consumed egg counts between each RNAi treatment and the EGFP control, with 95% confidence intervals, were estimated from the fitted models by back-transforming the contrasts on the log scale; ratios below 1 indicate reduced feeding relative to the EGFP control. All statistical analyses were performed in R v4.5.2 with the glmmTMB and emmeans packages.

For the greenhouse assay, the numbers of necrotic rings and lesions produced on each plant was analyzed using a generalized linear model (GLM) with a negative binomial error distribution and a log link function, with RNAi treatment as a fixed effect. The number of surviving insects was not included as an offset, as the analysis was intended to evaluate the overall effect of RNAi treatment on plant damage under the experimental conditions, including any effects associated with insect mortality. Each RNAi treatment was compared with the EGFP control using Dunnett’s multiple-comparison procedure. To assess the potential influence of insect survival on necrotic ring and lesion production, an additional analysis included the number of surviving insects at the end of the experiment as an offset, to examine whether treatment effects remained after accounting for differences in survival. As the timing of insect mortality and escape was not recorded, this analysis does not account for differences in the actual duration of feeding among experimental units.

---

**Table S1.**
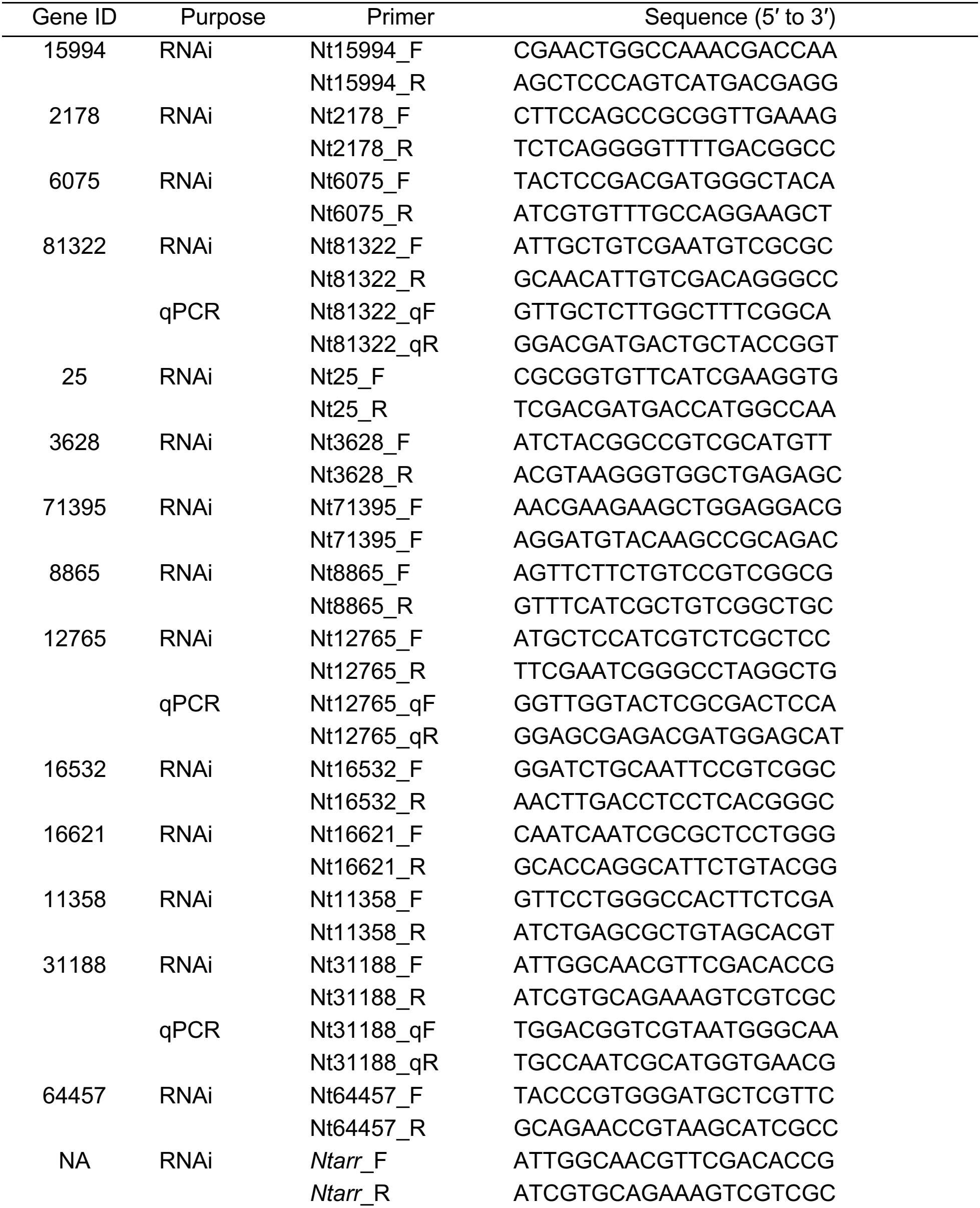
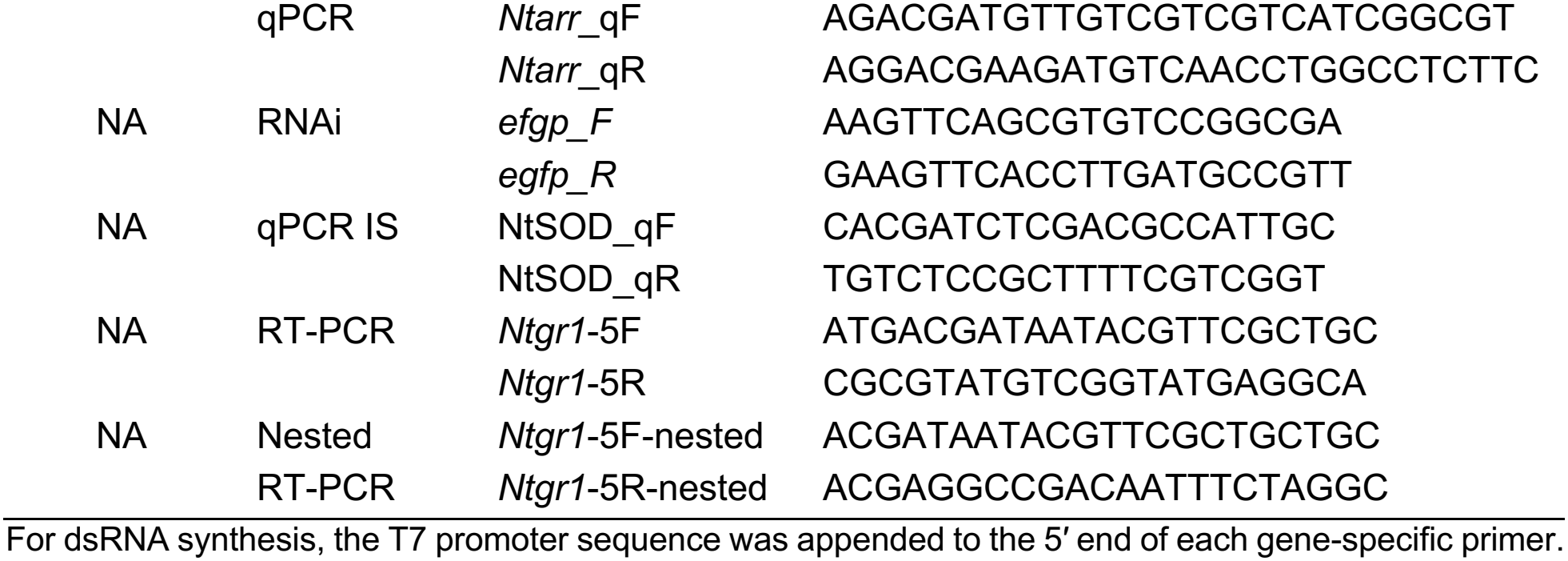
Primers used in this study, related to STAR Methods.

**Figure S1.**
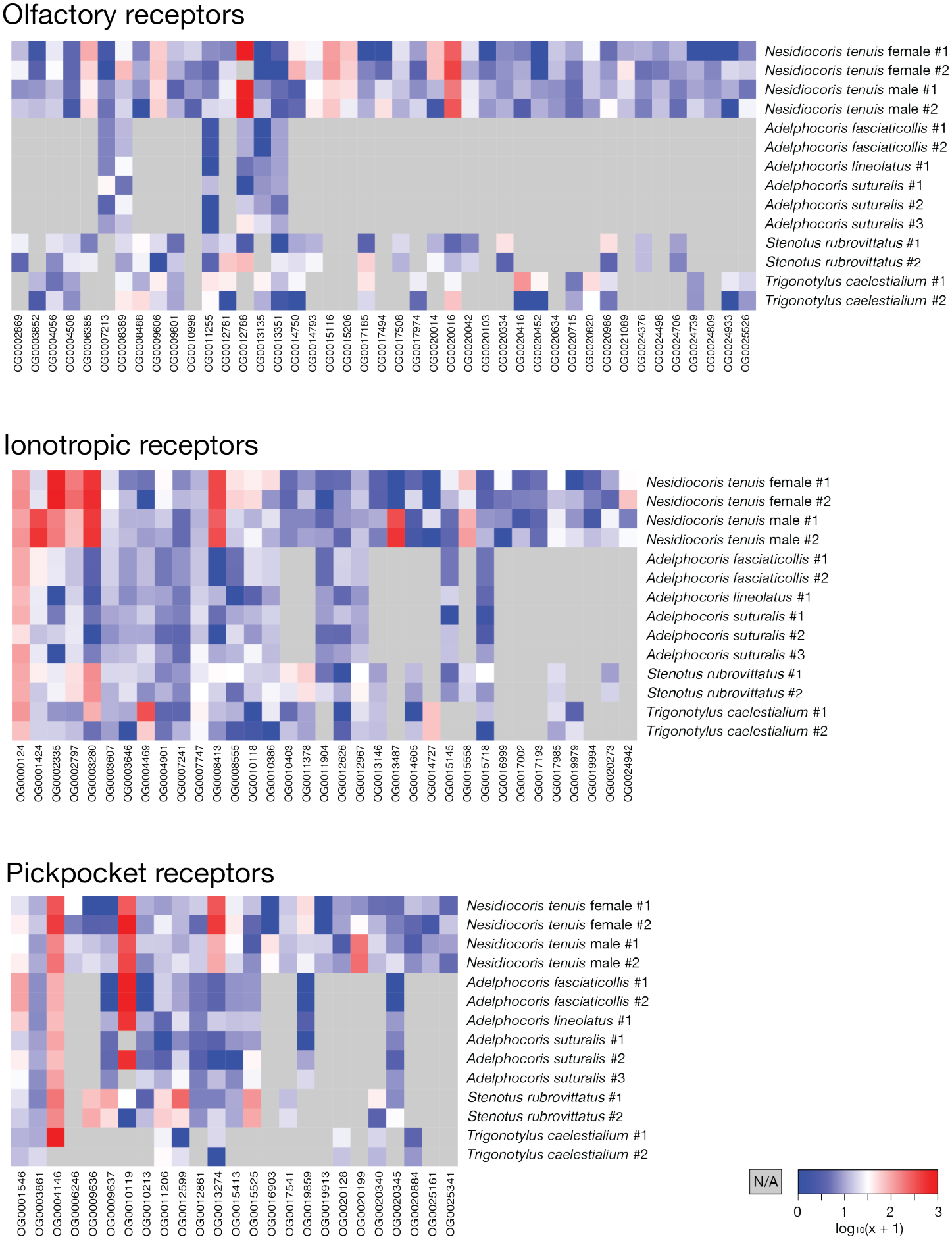
Expression patterns of olfactory, ionotropic, and pickpocket receptor orthogroups across species with different feeding habits, related to Figure 1. Heatmaps of transcript abundance (transcripts per million, TPM) for chemosensory receptor orthogroups (OGs) across species. Only genes with detectable expression in *N. tenuis* are included. Each row represents a species, and each column represents an OG. Transcript abundance is expressed as log_10_(TPM + 1). As the expression data were obtained from different species without cross-species normalization, the heatmaps illustrate expression patterns within each species rather than providing direct quantitative comparisons between species.

**Figure S2.**
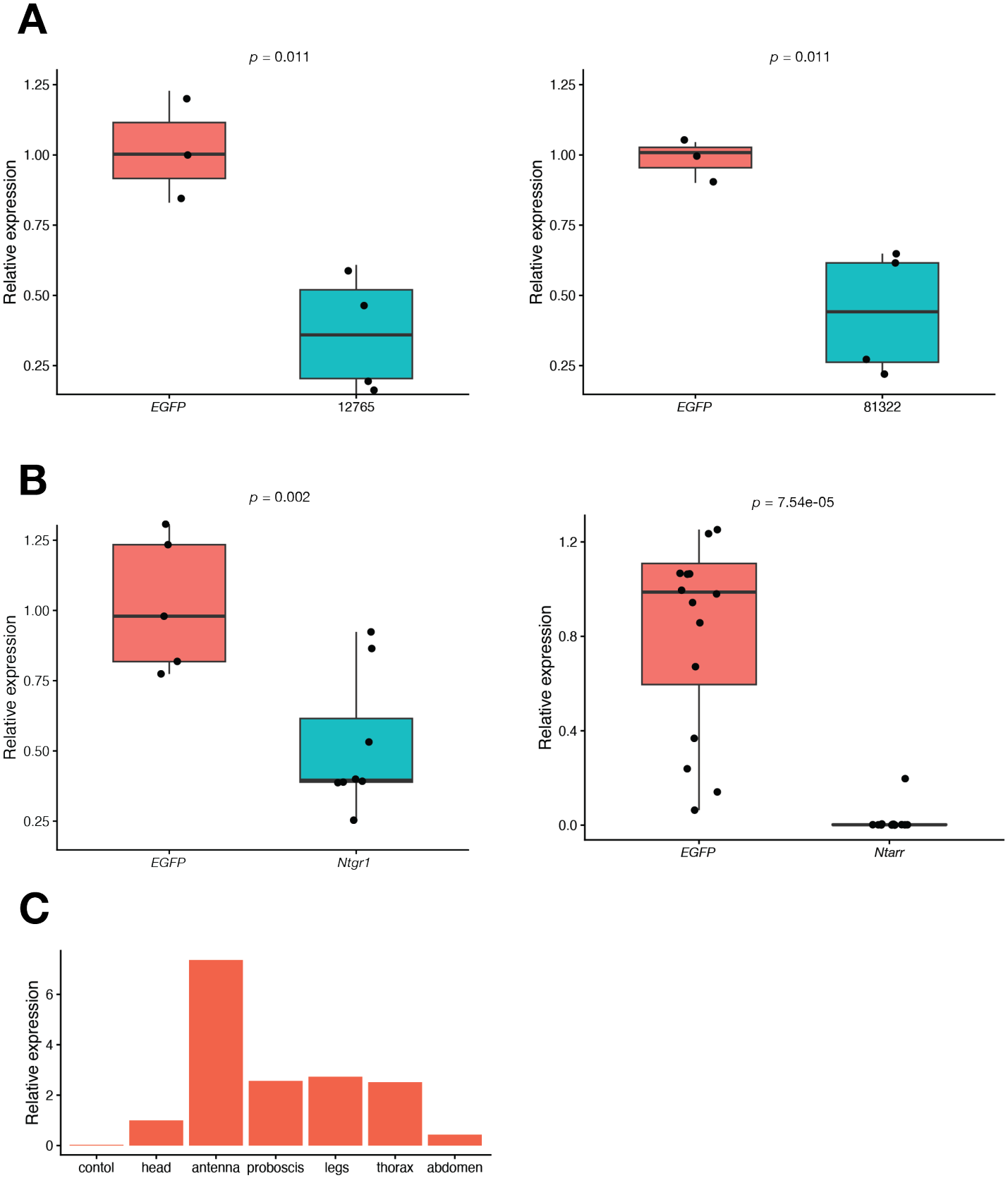
RNAi knockdown efficiency and tissue-specific expression of *Ntgr1*, related to Figure 2. (A) Knockdown efficiency of two selected genes after oral RNA interference (RNAi); expression of Gene IDs 12765 and 81322 decreased by 65% and 56%, respectively. (B) Knockdown efficiency of target genes after dsRNA injection; expression of *Ntgr1* and *Ntarr* decreased by 50% and 98%, respectively. (C) Tissue-specific expression of *Ntgr1*. No-template control was included as negative control. Total RNA was extracted from the head, antennae, proboscis, tarsi, thorax, and abdomen, and the reverse-transcribed cDNA was quantified by quantitative PCR (qPCR). The head sample excluded the antennae and proboscis. Tissues were pooled from 100 individuals to represent typical expression levels.

**Figure S3.**
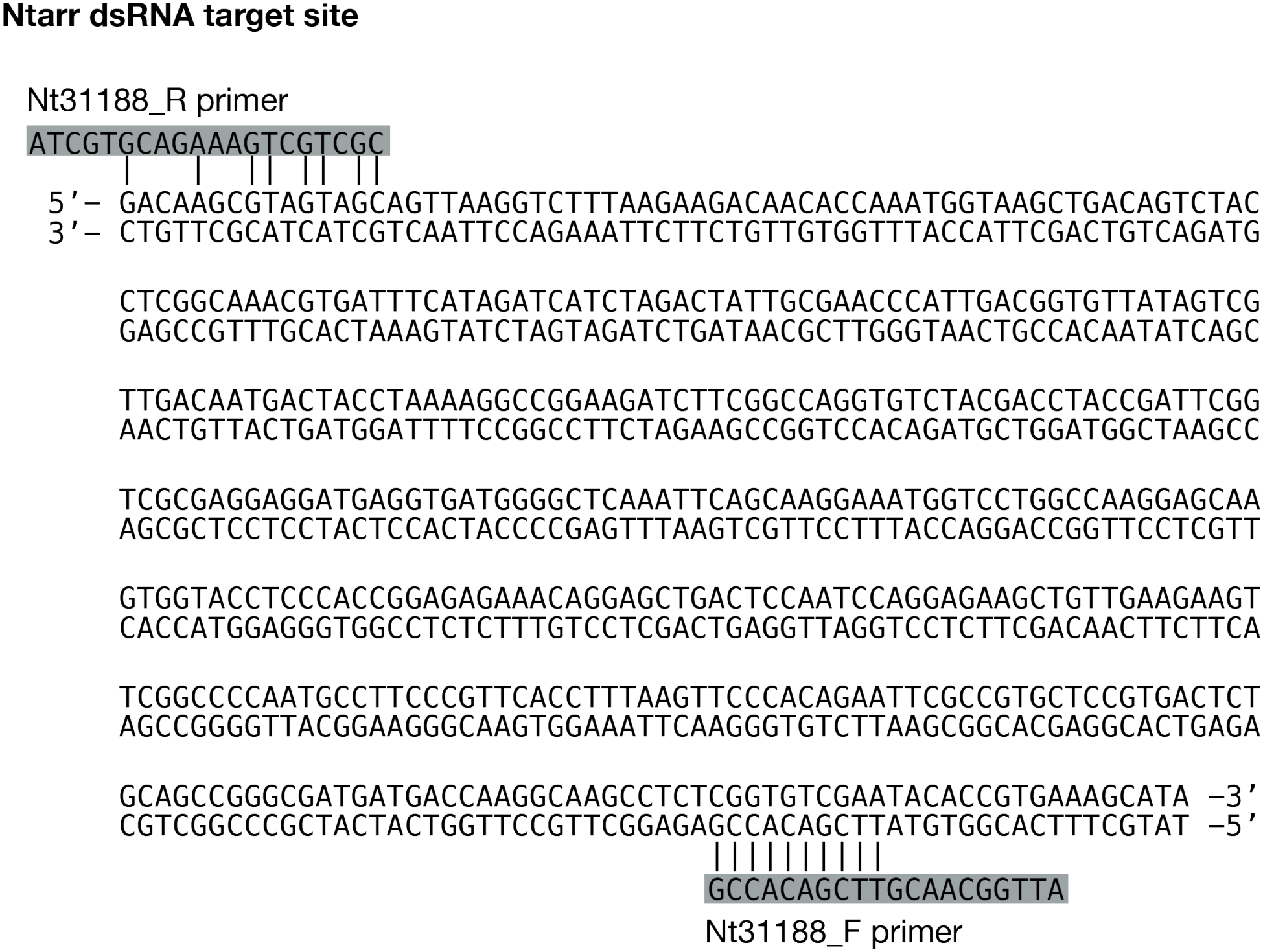
Unexpected amplification of *Ntarr* by primers designed for *Ntgr1*, related to Figure 3. Schematic showing the region of *Ntarr* (*N. tenuis* arrestin) amplified by primers targeting *Ntgr1*, illustrating nonspecific amplification of a non-target gene.

**Figure S4.**
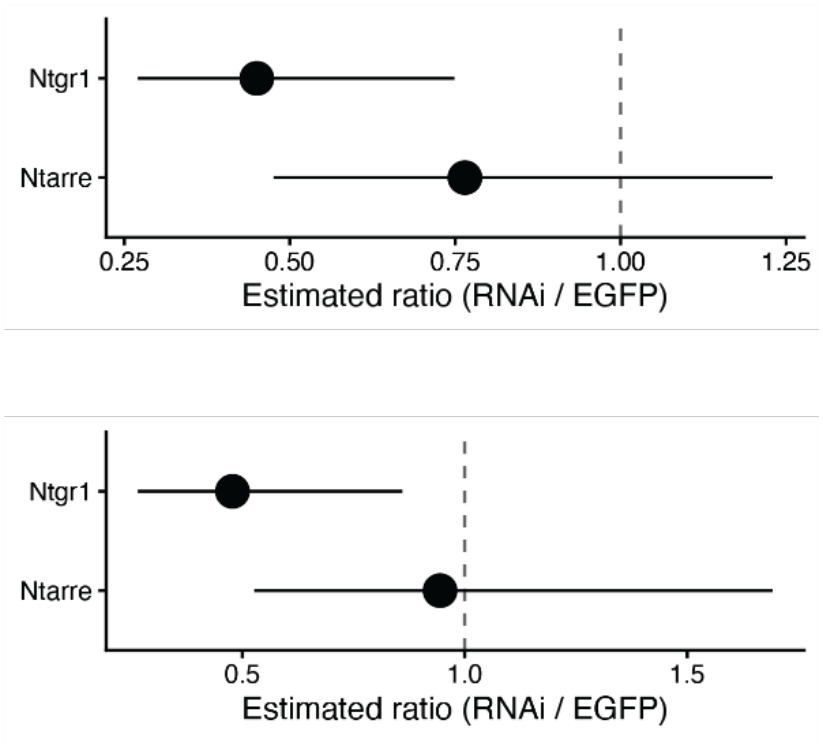
Evaluation of plant damage after accounting for insect survival, related to Figure 3. Plant damage was analyzed using a generalized linear model that included insect survival as an offset. Points indicate estimated marginal means, and error bars indicate 95% confidence intervals. Pairwise comparisons with the EGFP control were performed using Dunnett-adjusted post hoc tests. *Ntgr1* knockdown (KD) significantly reduced plant damage relative to the EGFP control (*p* = 0.001 and *p* = 0.0102; Dunnett-adjusted tests), whereas *Ntarr* KD had nonsignificant effects (*p* = 0.3538 and *p* = 0.9554; Dunnett-adjusted tests).

**Figure S5.**
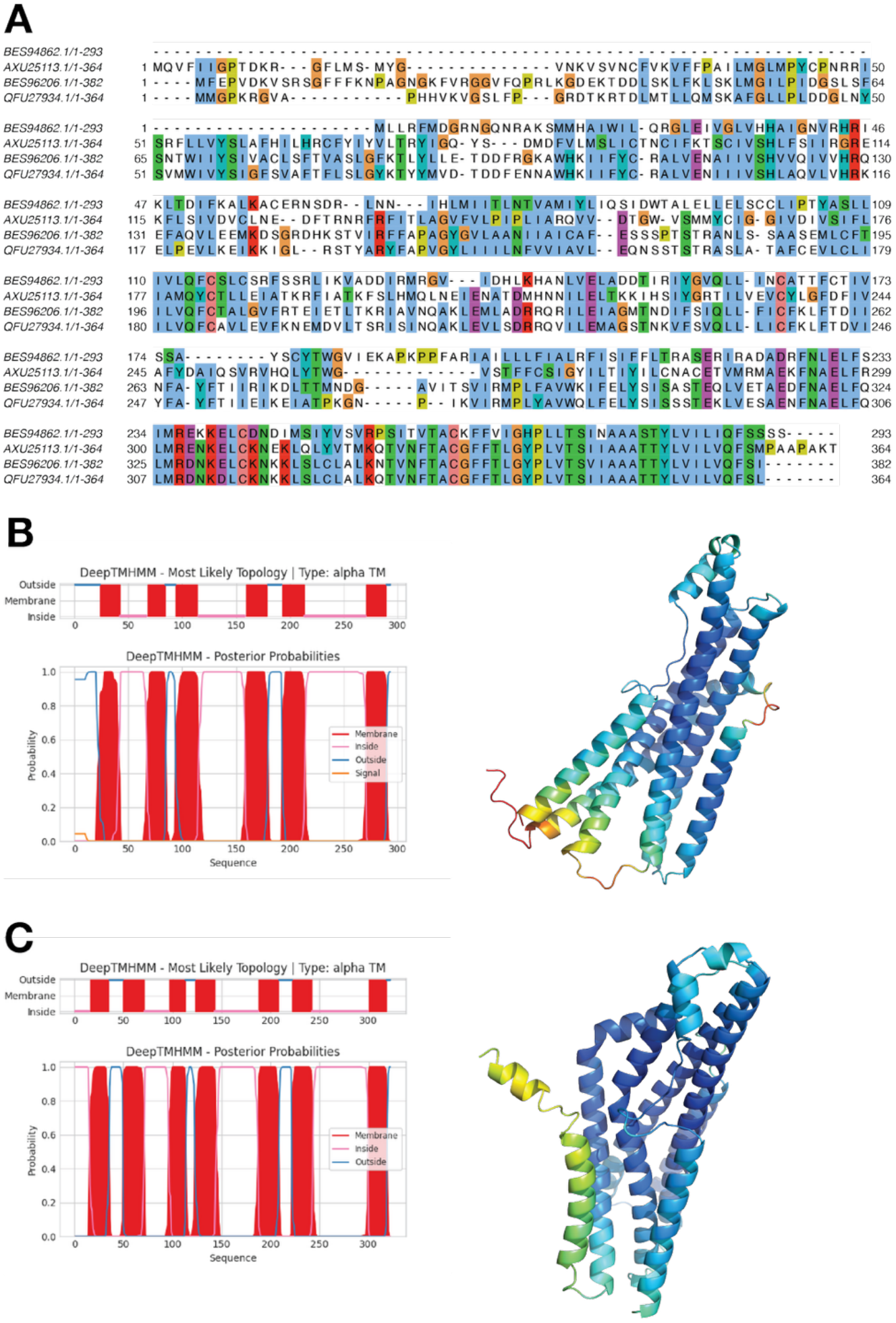
Determination of the full-length *Ntgr1* sequence, related to Figure 4. (A) Multiple sequence alignment of the partial *Ntgr1* sequence and its homologs, showing that the partial sequence lacks the 5′-terminal region. (B, C) Transmembrane domain prediction (DeepTMHMM) and 3D structure prediction (ColabFold) for the 5′-truncated (B) and full-length *Ntgr1* (C) sequences. Both methods predicted seven transmembrane domains for the full-length amino acid sequence.

**Figure S6.**
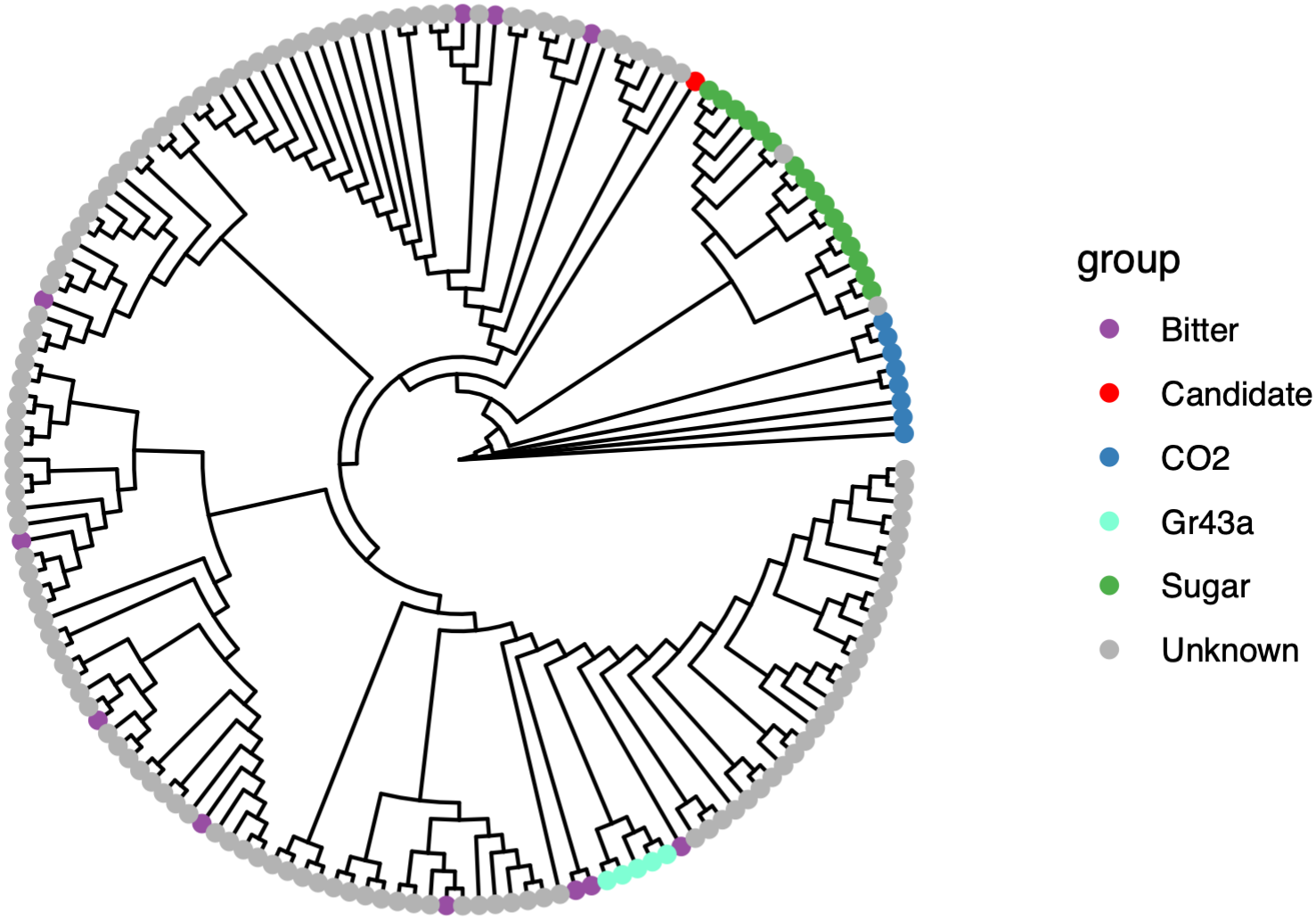
Phylogenetic tree of insect gustatory receptors, related to Figure 4. Phylogenetic tree constructed from 169 insect gustatory receptor amino acid sequences, including 40 receptors with known ligands. Ntgr1 was placed within a clade containing functionally characterized bitter receptors, consistent with the phylogenetic analysis using a smaller dataset.

**Figure S7.**
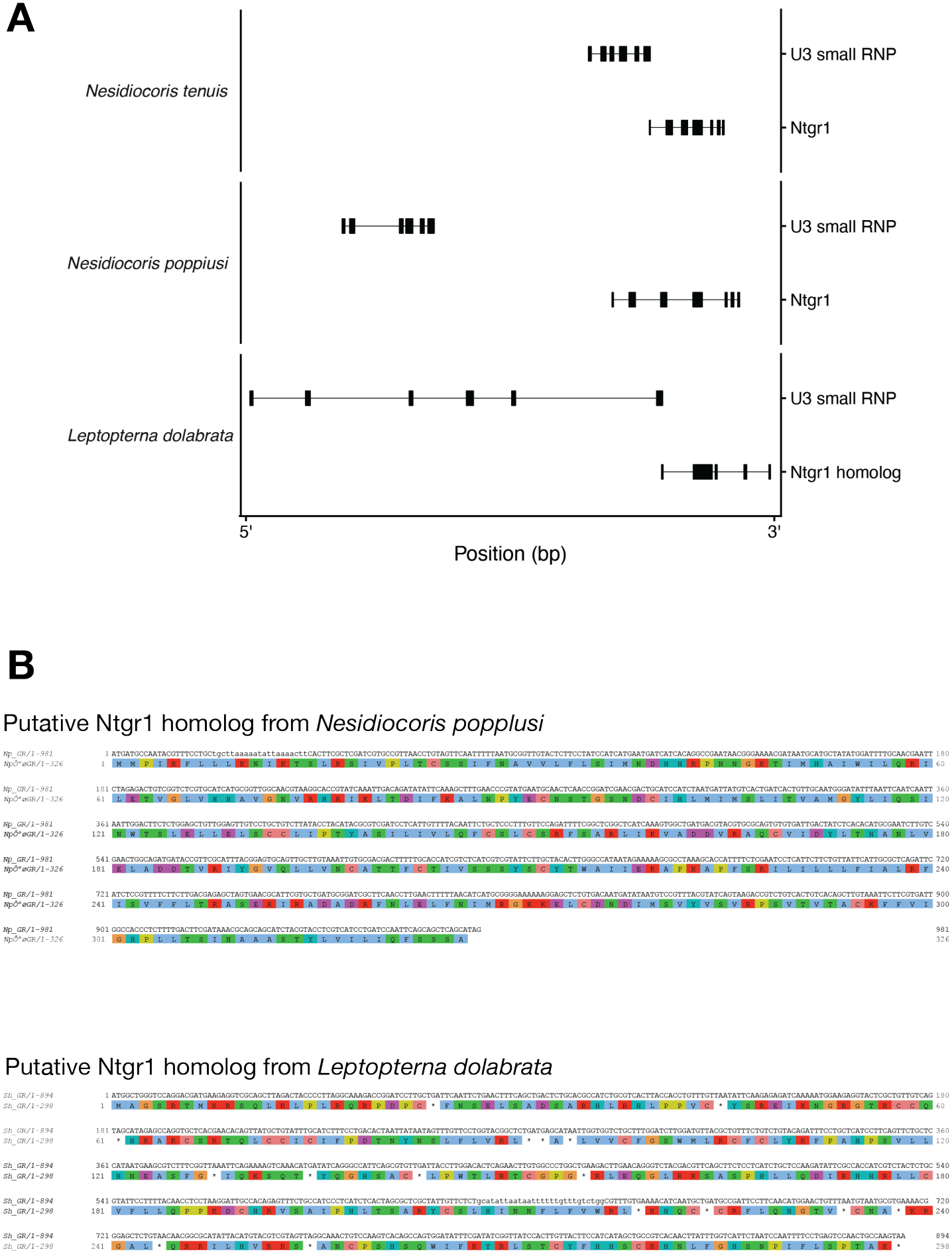
*Ntgr1* homologs, related to Figure 5. (A) Gene models of *Ntgr1* and its homologs. In the three species shown, synteny between the upstream U3 small nucleolar ribonucleoprotein (RNP) gene and the gustatory receptor (Gr) gene is conserved, and the coding sequences (CDSs) partially overlap in *Nesidiocoris tenuis* and *Leptopterna dolabrata*. (B) The putative homolog of *Nesidiocoris poppiusi* showed no abnormalities throughout its full-length sequence, whereas the *L. dolabrata* sequence contained multiple premature stop codons.

